# Disruption of macrophage antimicrobial nitric oxide production by palmitate via impaired nicotinamide nucleotide metabolism

**DOI:** 10.64898/2026.12.22.776143

**Authors:** Geremy Clair, Youngki You, Daniel Zamith-Miranda, Megan L. Smith, Ethan G. Stoddard, Panshak Dakup, Soumyadeep Sarkar, Emily C. Elliott, Meagan C. Burnet, Young-Mo Kim, Kwame Attah, Vanessa L. Paurus, Gina M. Many, Raghavendra G. Mirmira, Joshua D. Nosanchuk, Sarah A. Tersey, Ernesto S. Nakayasu

**Affiliations:** Biological Sciences Division, Pacific Northwest National Laboratory, Richland, WA, 99354, USA; Department of Medicine: Division of Infectious Diseases and Department of Microbiology and Immunology, Albert Einstein College of Medicine, Bronx, NY 10461, USA; Department of Medicine and the Kovler Diabetes Center, The University of Chicago, Chicago, IL, 60637, USA; Covenant HealthCare College of Medicine, Central Michigan University, Mount Pleasant, MI, 48859, USA

## Abstract

Metabolic disorders such as obesity and type 2 diabetes are known to increase the severity of viral, bacterial and fungal infections. While elevated circulating fatty acids, including palmitate (FA 16:0), are known to induce pro-inflammatory signaling, whether fatty acid toxicity affects antimicrobial activity in immune cells such as macrophages through signaling events or metabolic exhaustion remains unclear. Here, we showed that palmitate in synergy with pro-inflammatory cytokines triggers a collapse of nicotinamide nucleotide and bioenergetic homeostasis, drastically reducing antimicrobial defense, in particular, nitric oxide (NO) production. Using murine RAW 264.7 macrophages, we tested the influence of inflammation, free-fatty acid (FFA) overload, and microbial challenges both individually and in combination. We showed that hyperlipidemia combined with inflammatory signals caused a marked drop in cellular nicotinamide adenine dinucleotide (NAD) and ATP. Subsequent integrated proteomics, lipidomics, and metabolomics revealed profound changes in the molecular profiles of the cells, including important shifts in central carbon metabolism and nitrogen metabolism, resulting in strongly reduced NO production in response to microbial challenge. The relevance of these effects was confirmed in primary macrophages that presented a reduced ability to clear *Saccharomyces cerevisiae.* Finally, we tested and identified potential pharmaceutical avenues that could alleviate the deleterious effect of free fatty acids on cellular metabolism. Our data show that palmitate interferes with macrophage antimicrobial response by reducing nicotinamide nucleotide metabolism, impairing NO production.

## INTRODUCTION

Metabolic disorders, including obesity and diabetes, represent major global health challenges that severely weaken the host’s ability to combat infectious pathogens [1, 2]. For instance, individuals with diabetes exhibit a markedly higher incidence and severity of viral, bacterial, and fungal infections, resulting in higher morbidity and mortality likely due to the alteration of innate and adaptive immunity [2–4]. This elevated severity is driven in large part by two convergent systemic insults: glucotoxicity driven by chronic hyperglycemia and lipotoxicity driven by pathologically elevated circulating free fatty acids (FFAs) and lipoproteins [5–7].

Macrophages serve as key immune sentinels contributing to pathogen clearance through phagocytosis and helping to coordinate downstream innate and adaptive immune responses [8–10]. While the consequences of glucotoxicity on immune impairment are widely recognized [11–14], the precise mechanisms through which lipotoxicity, specifically from FFAs, impacts innate immune cells remain incompletely defined [15, 16]. Current evidence indicates that palmitic acid (FA 16:0), the most abundant circulating saturated fatty acid, provokes a robust response in macrophages by engaging cell-surface toll-like receptors (e.g., TLR4 and TLR2), modulating the production of intracellular metabolites such as diacylglycerols and ceramides. This induces endoplasmic reticulum stress and the generation of mitochondrial reactive oxygen species, driving NF-κB and NLRP3 inflammasome activation [17, 18]. However, whether FFAs modulate macrophage function through TLR pathways alone or by interfering with cellular metabolism [17], remains to be deciphered.

Recently, we identified a parallel metabolic collapse in insulin-producing pancreatic β cells, where palmitate and pro-inflammatory cytokines synergistically accelerate cell death [19]. In that setting, lipotoxicity and inflammatory stress reduced the expression of nicotinamide phosphoribosyltransferase (Nampt), the rate-limiting enzyme of the nicotinamide adenosine dinucleotide (NAD) salvage pathway, leading to severe depletion of intracellular NAD and apoptosis. Notably, we showed the cellular NAD pool could be replenished by supplementing the cells with NAD(H) precursors that bypass Nampt, nicotinic acid (NA), or nicotinamide mononucleotide (NMN) [20]. Whether comparable NAD(H) depletion and bioenergetic exhaustion occur in macrophages under inflammatory and infectious stress remains unexplored.

Mounting an innate immune response demands large quantities of NAD. Upon immune activation, NAD^+^ consumption occurs via poly-ADP-ribose polymerases (Parp), primarily Parp-1 which accounts for 85-90% of cellular Parp activity, which consume NAD^+^ to orchestrate DNA repair, chromatin remodeling and co-activation of NF-κB [21, 22]. Sirtuins serve as another major sink for cellular NAD^+^. Specifically, their catalytic mechanism couple substrate deacetylation with the breakdown of NAD^+^, transferring the target’s acetyl group to the ribose ring to produce O-acetyl-ADP-ribose [23]. Importantly, Sirtuin 1 (Sirt1) is a vital metabolic brake that deacetylates and represses NF-κB, specifically the p65/RelA subunit, restraining hyper-inflammatory injury [24–26]. Under sustained inflammatory and oxidative stress, excessive NAD^+^ breakdown can outpace its synthesis, leading to a NAD^+^ pool collapse. Importantly, the integrity of the NAD^+^ pool directly controls the NADP(H) redox system through NAD kinase (NADK), linking nucleotide cofactor status to nitrogen metabolism. The generation of microbicidal nitric oxide (NO), essential in macrophages and immune regulation [27, 28], happens through the citrulline-NO (urea) cycle requires the continuous activity of iNOS, which utilizes NADPH as an essential electron donor to oxidize L-arginine to L-citrulline and NO [29]. Consequently, exhaustion of the cellular NAD(P) pools could paralyze NO production.

We hypothesize that palmitate, synergizing with pro-inflammatory cytokines and/or fungal challenges, may drive macrophages into immunometabolism dysfunction like that observed in β cells, resulting in depletion of intracellular NAD(P)^+^ and ATP pools, possibly disrupting nitrogen metabolism and NO production. We postulate that this metabolic crash may dramatically disrupt microbial clearance, providing a mechanistic explanation for the elevated microbial disease burden in individuals with diabetes and hyperlipidemia. To test these hypotheses, we integrated multi-omics profiling with targeted bioenergetic and functional antimicrobial assays in immortalized macrophages. Then, we assessed if yeast clearance was impaired in primary murine macrophages in the presence of FFAs. Finally, using targeted pharmacological inhibitors, we interrogated key mechanistic nodes that could be leveraged to improve microbial clearance in obese and diabetic populations.

## METHODS

### RAW 264.7 cell culture and treatment

RAW 264.7 cells (ATCC) were maintained at 37 °C in a 5% CO₂ atmosphere in DMEM containing 4.5 g/L D-glucose, 4.5 g/L L-glutamine, 10% FBS, 100 units/mL penicillin, and 100 μg/mL streptomycin. For cell assay experiments, cells at 80% confluency were treated for 24 h with a cytokine cocktail consisting of 100 ng/mL mouse IFN-γ (R&D, Cat# 485-MI-100), 10 ng/mL mouse TNF-α (R&D, Cat# 410-MT-010), and 5 ng/mL mouse IL-1β (R&D, Cat# 401-ML-005) in presence or absence 400 μM palmitate (Cayman, CAS# 10006627) diluted from a 400 mM stock solution prepared in 0.5% fatty acid free BSA (Equitech-Bio, Inc. Cat#: BAH66). Zymosan (InvivoGen, CAS# 58856-93-2) treatments were prepared by diluting a 10 mg/mL stock solution to final concentrations of 200 μg/mL and 100 μg/mL in DMEM and incubating the cells for additional 24 h.

### Apoptosis, nicotinamide adenosine dinucleotide (NAD), and ATP assays

Apoptosis, NAD (total NADH + NAD^+^), and ATP levels were measured using Caspase-Glo, NAD/NADH-Glo, CellTiter-Glo® 2.0 assays, respectively, following the manufacture provided protocols (Promega Cat# G8092, G9071, and G9242). RAW 264.7 cells were treated with palmitate and the cytokine cocktail for 24 h. The appropriate amount of assay reagent was added to each well, and the plate was gently mixed for 30 s. After a 30-minute incubation, luminescence was measured using a microplate luminometer (BioTek Synergy H1) every 30 min over a 3-h period. For analysis, the time point yielding the highest signal was selected.

### NADP and NADPH assays

Intracellular NADP⁺ and NADPH levels were quantified using an NADP⁺/NADPH Assay Kit (Sigma-Aldrich, MAK479) according to the supplier’s instructions, with separate lysates prepared for NADP⁺ and NADPH measurements. Briefly, RAW 264.7 cells cultured in 12-well plates and treated with palmitate and the cytokine cocktail for 24 h following zymosan exposure for an additional 24 h. After incubation, cells were rinsed with ice-cold PBS, harvested, and pelleted by centrifugation. Pellets were resuspended in either NADP⁺ or NADPH extraction buffer and incubated at 60 °C for 5 min. To neutralize the extracts, 18 μL of assay buffer and 90 μL of the opposite extraction buffer were added. After centrifugation, 40 μL of the cleared supernatant was transferred to a 96-well plate for NADP⁺ and NADPH quantification. Next, 80 μL of working reagent was added to each well, and absorbance at 565 nm was recorded immediately (OD₀) using a microplate reader (BioTek Synergy H1). The plate was incubated at room temperature for 30 min, followed by a second measurement at 565 nm (OD₃₀). Standard curves for NADP⁺ and NADPH were generated in parallel, and sample concentrations were calculated by interpolation. The NADP⁺/NADPH ratio was determined from the derived concentration values.

### Griess Assay

NO concentrations in spent media were measured using the Griess assay following the manufacturer’s instructions (Promega, Cat# G2930). RAW 264.7 cells were treated with palmitic acid and the cytokine cocktail for 24 h, then exposed to 100 μg/mL or 200 μg/mL zymosan to simulate a pathogenic environment. The appropriate amount of assay reagent was added to each well, mixed gently for 30 s, and absorbance was measured within 30 min using a microplate reader (BioTek Synergy H1) set to a wavelength filter range of 520–550 nm.

### MPLEx of RAW 264.7 macrophages treated with cytokines, zymosan, and palmitate

For multi-omics experiment, RAW 264.7 cells were grown in 6-well plates and treated with cytokines in combination with palmitate and zymosan as described above. After treatment, cells were rinsed twice with DPBS (Thermo, Cat#14190144) and harvested by scraping in 1 mL DPBS. Cells were centrifuged at 2000 rpm at 4 °C for min and pellets were stored at −80 °C before extraction. Cell pellets were subjected to simultaneous <u>m</u>etabolite, lipid and <u>p</u>rotein <u>ex</u>traction (MPLEx) as previously described [30], and result fractions were submitted to specific omics analysis pipelines as described in the following sections.

### Proteomics analysis

Extracted proteins were washed with 20 °C methanol for 5 minutes and pelleted by centrifuging at 15,000 x g for 5 min at 4 °C. After removing the methanol and air drying, samples were dissolved in 8 M urea prepared in 100 mM ammonium bicarbonate. Cysteines were reduced by adding 500 mM dithiothreitol to a final concentration of 5 mM and incubating for 30 min at 60 °C with 850 rpm shaking. Cysteines were then alkylated by adding 400 mM iodoacetamide to a final concentration of 40 mM and incubating for 1h at 37 °C with 850 rpm and protected from the light. Samples were diluted ten folds with 100 mM ammonium bicarbonate and 1 M CaCl_2_ was added to a final concentration of 1 mM. Proteins were digested for 3 h at 37 °C with 1/50 sequencing-grade trypsin (Promega)/protein ratio. Peptides were solid phase extracted with C18 cartridges as previously described [31]. Peptides were analyzed by LC-MS/MS in a nanoAcquity UPLC system (Waters) connected to an orbitrap mass spectrometer (Q-Exactive HF) using data-dependent acquisition as previously described in detail [31]. Peptide identification was performed with MSFragger v4.0 embedded in Fragpipe v21.1 against the Mus musculus SwissProt sequences of the Uniprot Knowledgebase downloaded on June 7, 2024. Peptides were search considering strict trypsin cleavage in both termini and 20 ppm tolerance for both parent and fragment masses. Protein N-terminus acetylation and methionine oxidation were set as variable modifications, and cysteine carbamidomethylation as fixed modification. Quantitative features were extracted with IonQuant v1.10.12 using the match between runs with default parameters.

### Lipidomics analysis

Extracted lipids were dried in a vacuum centrifuge and resuspended in 10% chloroform/90% methanol for LC-MS/MS analysis. Lipids were loaded into a trap column (Acquity UPLC CSH C18 VanGuard Pre-column, 130 Å, 1.7 µM, 2.1 mm × 5 mm, Waters) and chromatographed in a reverse phase column (Acquity UPLC CSH C18 column, 130 Å, 1.7 µM, 3.0 mm × 150 mm, Waters) connected to a Waters Acquity UPLC H class system (Waters). The column oven was set at 42 °C and the flow rate was set 250 µL/min. The elution was done with a 34 min gradient of 40:60 (v:v) acetonitrile:water containing 10 mM ammonium acetate (solvent A) and 10:90 (v:v) acetonitrile:isopropanol containing 10 mM ammonium acetate (solvent B) with the following profile (min, %B) 0, 40; 2, 50; 3, 60; 12, 70; 15, 75; 17, 78; 19, 85; 22, 92; 25, 99; 34, 99). Mass spectra were collected in positive or negative modes in separate runs using a tribrid quadrupole ion-trap/orbitrap mass spectrometry (Lumos, Thermo Fisher Scientific). MS/MS spectra were collected with both high-resolution HCD (25%, 30%, 35% normalized collision energy) and low-resolution CID (38% normalized collision energy and activation Q = 0.18). Mass spectra data was converted to .abf format with ABF converter. Data was then processed with MSDIAL v4.90 using its embedded lipid library for species identifications. Parent mass tolerance was set at 0.02 Da and fragment mass tolerance at 0.25 Da. Adducts of [M-H]^−^, [M-H_2_O-H]^−^, and [M + Cl]^−^ were considered for negative mode, and [M + H]^+^, [M + NH_4_]^+^, [M + Na]^+^, and [M + K]^+^ for positive mode. Peaks were aligned with a tolerance of 0.25 min for retention time and 0.02 Da for-parent mass. Identification of lipid species were manually inspected based on the fragmentation pattern compared to the library theoretical MS/MS and retention times relative to other species with different number of carbons or double bonds. Peak heights were extracted and used as quantitative measurements.

### Metabolomics analysis

Metabolites were dried in a vacuum centrifuge, then incubated with 30 mg/mL methoxyamine in pyridine for 90 min at 37 °C with shaking and derivatized with N-methyl-N-(trimethylsilyl)trifluoroacetamide (MSTFA) (Sigma-Aldrich) with 1% trimethylchlorosilane (TMCS) (Sigma-Aldrich) at 37 °C with shaking for 30 min [32]. Derivatized metabolites were analyzed using an Agilent GC 7890A equipped with an HP-5 MS column (30 m × 0.25 mm × 0.25 μm; Agilent Technologies, Santa Clara, CA) and coupled with a single quadrupole MSD 5975C (Agilent Technologies). Samples were injected into a splitless port set at 250 °C with an initial oven temperature of 60 °C. After 1 min, oven temperature was increased to 325 °C at a rate of 10 °C/min, and finished with a 5-min hold at 325 °C. The data files were calibrated with external calibration of fatty acid methyl ester and converted to retention time indexes. Molecules were identified by matching experimental retention indices and/or mass spectra to an in-house augmented version of FiehnLib, NIST23, Wiley 11^th^ edition, and public MS-DIAL databases [33, 34].

### Omics Data Availability

Mass spectrometry raw data were deposited in MassIVE repository, a member of the ProteomeXchange Consortium, under the accession number: MSV000104479.

### Statistical analysis

Cellular and biochemical assay data were analyzed in GraphPad Prism software (v11.2.0). Two-way ANOVAs with post-hoc Tukey’s multiple comparisons tests were performed on NAD, Caspase 3/7 Glo, and CellTiter-Glo (cellular ATP) assay results from RAW 264.7 cells treated with cytokines and palmitate, alone and in combination. Three-way ANOVAs with post-hoc Tukey’s multiple comparisons tests were performed on Griess assay and NADP⁺/NADPH assay results from RAW 264.7 cells treated with cytokines, palmitate, two doses of zymosan, and their combinations. Two-way ANOVAs with post-hoc Tukey’s multiple comparisons tests were performed on NAD, Griess, and CFU assays from BMDMs treated with cytokines and palmitate, alone and in combination. A three-way ANOVA with post-hoc Tukey’s multiple comparisons test was performed on Griess assay results from BMDMs treated with cytokines, palmitate, and two doses of zymosan, alone and in combination.

Omics datasets were analyzed using RomicsProcessor v2.0 [35] using the following procedure. For each run type (e.g., positive/negative ionization mode), after inspecting the signal from blank and QC pools these samples were removed, zero values were converted to NAs, intensities were log2-transformed and median centered, then when a modality (e.g., metabolomics and lipidomics) had more than one run type the run type were combined in a single object. Sample relatedness was evaluated by hierarchical clustering and Principal Component Analysis (PCA), outlier were screened using a multiparametric Mahalanobis distance as previously described [36]. Analytes were retained for quantitative analysis only if they were detected in at least 60% of the sample within any given experimental group. Three complementary statistical test were applied (i) one-way ANOVA on the main experimental “condition” factor (cytokine +/-, FA 16:0 +/-, zymosan +/-); (ii) pairwise Student’s t-test between treatment groups (requiring ≥60% in the groups to be compared; and (iii) binomial generalized linear model (GLM) to evaluate qualitative presence/absence shifts for the analytes complementing the quantitative t-test. Quantitative values for each dataset were imputed using the method developed by Tyranova et al. method [37] prior to perform a fuzzy-C-means clustering to reveal condition-dependent abundance patterns. Proteins enrichment analyses were carried using the EASE method using ProteinMiniOn (v0.3.0). Lipid enrichments were carried using the EASE method using Lipid MiniOn (v2.0.0) [38].

### Bone marrow-derived macrophages (BMDM) NAD, Griess, and yeast killing assays

BMDM were differentiated from bone marrows isolated from C57BL/6 mice around 2 months old. The cells were incubated with RPMI 10% FBS and G-CSF 25 μg/mL for 4 days until the addition of fresh media containing G-CSF. After 7 days BMDMs were detached from the plates using cell scraper, counted and plated into 96-well plates at 10^5^ cells/mL (clear bottom white plates were used for the NAD assay and standard plates were used for the NO and killing assays. The cells were incubated for 24 h at 37 °C and 5% CO_2_. Cells were treated with a combination of cytokines and palmitate as described above for RAW 264.7 cells and incubated for 24 h at 37 °C and 5% CO_2_. Total NAD (NADH + NAD+) was quantified using the NAD/NADH-Glo Assay (Promega) as described above. For the NO assay, treatments were renewed in fresh media containing, or not, zymosan at 25 or 50 μg/mL and incubated for additional 24 h at 37 °C and 5% CO_2_ and NO was quantified in the supernatant by Griess assay as described above. For yeast killing assay, *Saccharomyces cerevisiae* (inoculated yeast one day before in Sabouraud broth) was washed in PBS, counted and co-incubated with the BMDM (moi = 1) in the presence of renewed treatments for 24 h at 37 °C and 5% CO_2_. The supernatant was used for NO quantification by Griess assay and cell pellets were lysed with distilled water, and plated onto Sabouraud-agar plates, incubated for 48 h at 30 °C for colony forming units (CFU) counting.

## RESULTS

### Modeling of the inflammation, hyperlipidemia, and pathogenic challenge

To recapitulate the convergence of metabolic hyperlipidemia, systemic inflammation, and fungal challenge that can be deleterious for individuals with diabetes and obesity, we established a two-stage *in vitro* stress model in murine RAW 264.7 macrophages. The macrophages were either treated or not for 24 h with a cocktail of pro-inflammatory cytokines (100 ng/mL IFN-Ɣ, 10 ng/mL TNF-α, and 5 ng/mL IL-1β). In combination with the cytokine treatment, we evaluated the possible effect of FFAs in the presence or absence of palmitate (FA 16:0). Palmitate addition to the media is used to model general hyperlipidemia, as it is the predominant circulating free fatty acid elevated in metabolic syndromes [39] (**Fig. 1A**). Following the initial 24-h priming phase, the cells were subjected to a 24-h secondary challenge with zymosan, a cell-wall preparation from *Saccharomyces cerevisiae,* to mimic a fungal encounter. Zymosan is recognized by TLR2 and Dectin-1, which are key pattern-recognition receptors (PRRs) working together to detect fungal and bacterial pathogens [40, 41]. Because the rapid induction of inducible nitric oxide synthase (iNOS) and sustained nitric oxide generation are critical functional hallmark of macrophage microbicidal activity alongside cytokine release it will serve as our primary readout of immune defense potential.

**Figure 1.**
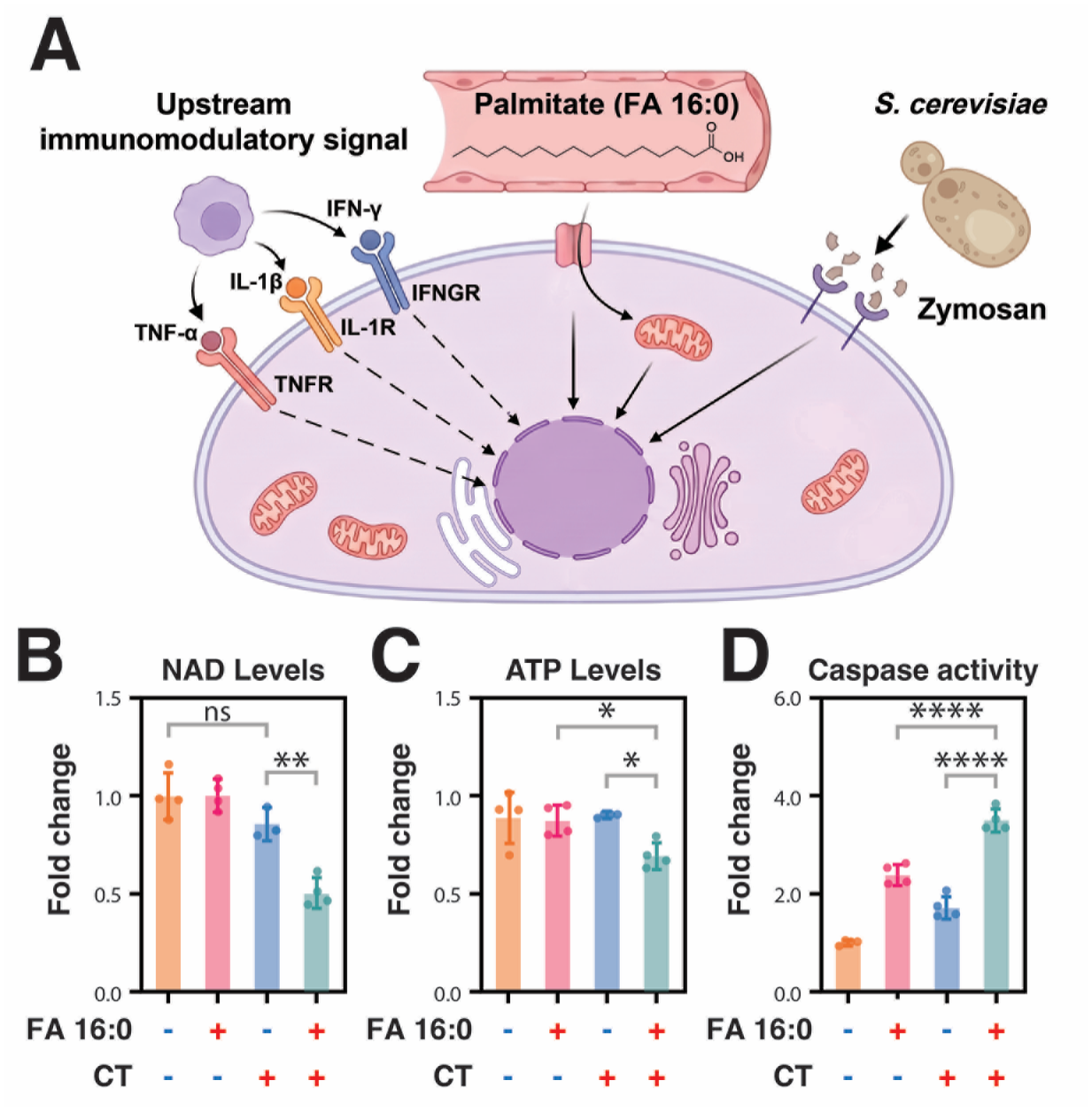
Our study design evaluated the combinatorial impact of pro-inflammatory cytokines, zymosan, and high fatty acid exposure in macrophages. **(A)** schematic of the Study design detailing the three different exposures to which macrophages were either exposed to or not in a combinatorial fashion. **(B)** impact of 24 h exposure with cytokines (CT, IFNγ + IL-1β + TNFα) and FA 16:0 on the levels of NAD, ATP, and caspase activity (n=3 for each treatment combination). ∗ *P*<0.05, ∗∗ *P*<0.01, ∗∗∗ *P*<0.001, ∗∗∗∗ *P*<0.0001; ns, not significant.

We first evaluated if proinflammatory signals or palmitate alter NAD and ATP levels after the 24-h exposure. We found that palmitate or cytokine treatments alone had no significant effects. However, co-exposure resulted in significant reductions in both cellular NAD (**Fig. 1B**) and ATP (**Fig. 1C**), consistent with reduced cellular metabolic capacity. Palmitate and cytokine exposures also increased apoptotic caspase 3/7 activity, with co-treatment further enhancing apoptosis (**Fig. 1D**). These results are consistent with previously observed palmitate-promoted NAD depletion and apoptosis of cytokine-treated MIN6 pancreatic β-cell line [19] and allow us to extend these findings to macrophages.

### Multi-omics profiling reveals condition-specific remodeling of the macrophage proteome, lipidome, and metabolome by palmitate

To evaluate the role of the different treatments, we generated four replicate macrophage cultures for each treatment group in a 2 x 2 x 2 factorial design. Cells were initially treated with or without cytokines and palmitate for 24 h, followed by incubation with or without zymosan for an additional 24 h, Yielding eight treatment groups at the 48-h time-point. To maximize the depth of coverage and biological concordance across modalities, we extracted different molecular classes using the MPLEx method [30]. MPLEx is a solvent-based extraction technique that enables <u>M</u>etabolite, <u>P</u>rotein, and <u>L</u>ipid <u>Ex</u>traction and partition in separate fractions from a single-biological sample. Following tryptic digestion of the proteins into peptides, each molecular fraction was analyzed on a dedicated state-of-the-art mass spectrometry-based analytical platform.

Analytes were retained for quantification only when confidently detected in at least three out of four biological replicates in at least one experimental group. This filtering yielded to the quantification of 4,445 unique proteins, 1,576 distinct lipids, and 171 polar metabolites (104 attributed a chemical identity and 67 non-identified). Following log_2_-transformation and median-centering, principal component analyses (PCAs) were performed for each analyte class (**Fig. 2A-C**). Across all three modalities, samples belonging to the same experimental group clustered together and were segregated from the other experimental conditions, evidencing that the low-grade inflammation, FFA, and zymosan activation and their combination all had substantial effect on RAW 264.7 macrophages. We evaluated if the samples belonging to each group segregated from each other in a PCA space comprising the first three principal components.

**Figure 2.**
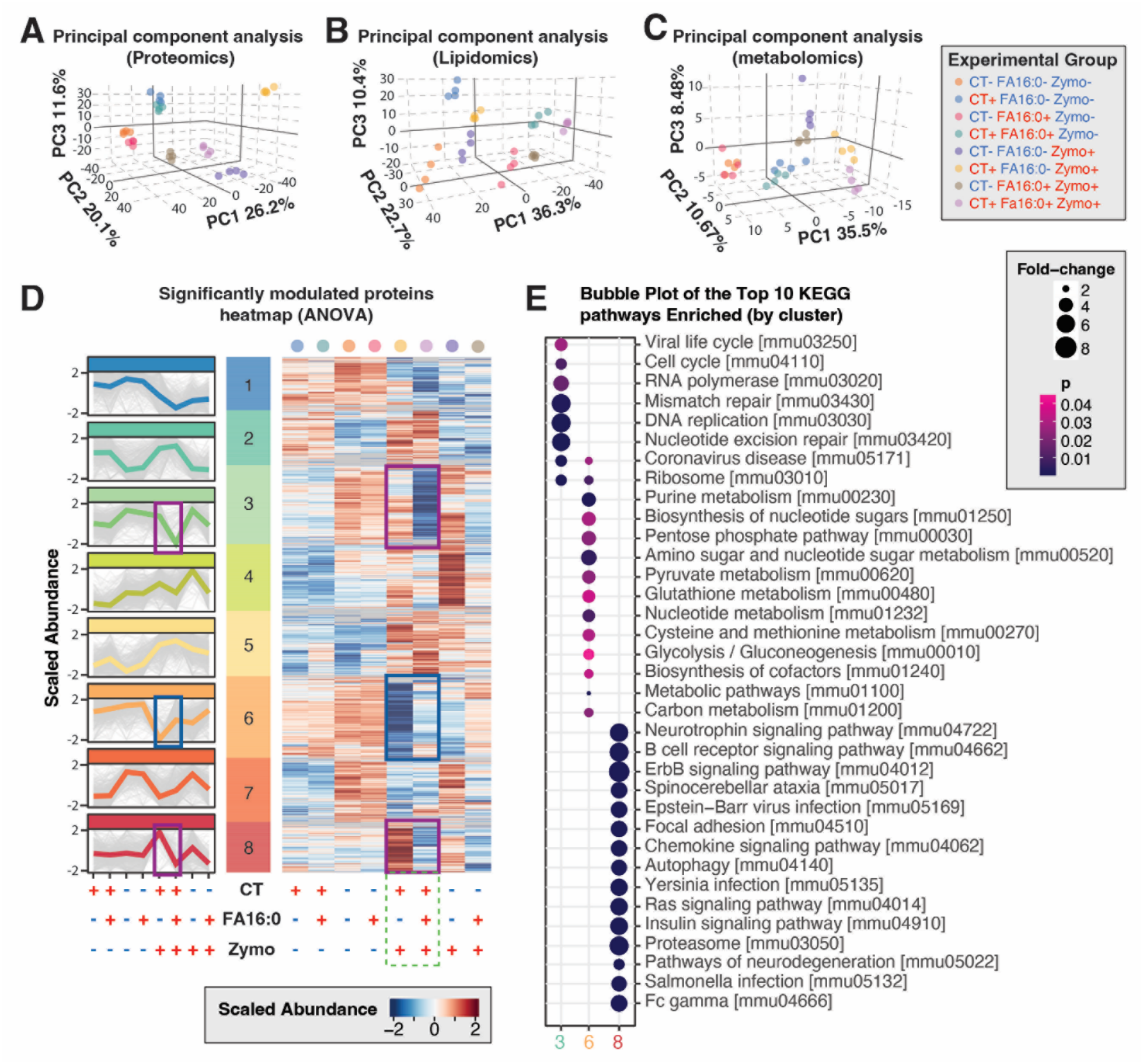
Multiomics profiling revealed condition-specific remodeling of the macrophages’ proteome, lipidome, and metabolome. **(A-C)** principal component analysis (PCA) sample plot of raw 264.7 macrophages across the eight treatment conditions (n=4 for each treatment) at the 48-h time point: **(A)** proteome PCA, **(B)** lipidome PCA, and **(C)** metabolome PCA. **(D)** Standardized abundance profiles of condition-specific protein modules identified by fuzzy c-mean (FCM) for the proteins with an ANOVA *P*<0.05. Centroid lines represent mean cluster trajectories; boxes highlight changes in cytokine and zymosan exposed cells in presence/absence of palmitate. **(E)** Top10 enriched KEGG pathways for the FCM clusters 3, 6, and 8 presenting the strongest change in protein abundance upon FA 16:0 exposure (EASE score *P*<0.05).

### Proteomics analysis revealed that palmitate has a striking effect under pro-inflammatory and microbial-challenge condition

To deconvolute complex regulatory patterns across these multifactorial conditions, we performed T-tests and GLM binomial test to determine the analytes modulated between paired conditions. In addition, we performed ANOVA test to identify the molecules with different abundance patterns and implemented soft clustering using fuzzy c-means (FCM) on the modulated proteins (ANOVA *P* < 0.05, 3,930 proteins). This approach revealed condition-specific protein trajectories across the experimental conditions. Notably, FCM isolated three distinct clusters, the Clusters 3, 4, and 8 (**Fig. 2D**), where the abundance profiles were strongly and selectively modulated by palmitate (FA 16:0^+^ vs. FA 16:0^-^) under inflammatory and fungal-challenge condition (cytokine + zymozan).

Clusters 3 and 8 comprised of proteins with abundances that were elevated in activated macrophages by cytokines + zymosan but were suppressed upon palmitate co-exposure, highlighting cellular programs whose normal immune induction is blunted by saturated fatty acids. KEGG pathway enrichment analysis revealed that many pathways were repressed (EASE *P*<0.05) by the presence of elevated fatty acids (e.g., in Cluster 3 and 8) including “Cell cycle”, “DNA replication”, “Autophagy”, “Proteasome”, or “Insulin signaling pathway”. Multiple pathways involved in microbial response in these macrophages were also repressed in pathways involved in pathogen infection or response suggesting a dampen reactivity to pathogens. These pathways included: “Viral life cycle”, “Epstein-Barr virus infection”, “Yersinia infection”, or “Salmonella infection”. Conversely, Cluster 6 had proteins with reduced abundances in cells treated with cytokines + zymosan but increased upon palmitate co-exposure. KEGG pathway enrichment analysis revealed that many metabolic pathways were activated by the presence of palmitate (EASE *P*<0.05) suggesting a complete re-routing of central carbon metabolism. These pathways included “Carbon Metabolism”, “Glycolysis/gluconeogenesis”, “Pentose phosphate pathway”, or “Glutathione metabolism”. Importantly, proteins involved in nucleotide biosynthesis and metabolism were also more abundant, with significant enrichment of pathways including “Nucleotide metabolism”, “Purine metabolism”, “Biosynthesis of nucleotide sugars”. Of note the rate limiting step of purine/pyrimidine biosynthesis strictly requires NAD^+^ as an obligatory cofactor of inosine monophosphate dehydrogenase (IMPDH), an enzymatic checkpoint whose inhibition has been shown to impair nitric oxide production in macrophages [42].

### Palmitate alters both lipid class distribution and fatty acid profiles under pro-inflammatory and microbial-challenge conditions

Robust changes were observed in the lipidomics profiles between different conditions, including lipidomics change that seemed to be primarily driven by the presence of palmitate (FCM Clusters 5 and 6, **Sup. Fig. 1A-B**). However, specific changes seem to happen under pro-inflammatory and fungal-challenge conditions (cytokine + zymosan, FCM Clusters 2 and 7 in **Sup. Fig. 1A-B**). On one hand, specific classes of lipids seemed to be enriched in macrophages when exposed to palmitate including diacylglycerol (DG), Phosphatidylglycerol (PG), phosphatidylserine (PS), or neutral glycosphingolipids (**Sup. Fig. 1B**). On the other hand, other lipid classes were depleted, including phosphatidylcholine (PC), fatty acids (FA), and the mitochondrial cardiolipins (CL).

To simplify the interpretation, we focused on the comparison of the following conditions: cytokine + zymosan and cytokine + FA 16:0 + zymosan, representing the presence and absence of palmitate in pro-inflammatory and pathogenic fungal challenge. In the lipids less abundant in the presence of palmitate (cytokine + FA 16:0 + zymosan), enrichment analyses indicated significant enrichment of “Phosphosphingolipids [SP03]”, particularly of “Sphingomyelin [SM]” (EASE *P*<0.05, **Fig. 3A**). There was also reduced abundance of specific “Glycerophospholipids [GP]” main or sub-classes including “Phosphatidylcholine [PC]” and “Ether−linked phosphatidylcholine [EtherPC]”. Finally, there was an overall reduction of very long chain fatty acids (VLCFA, number of chain carbons > 22) linked to lipid head groups. Of note, NADPH is required for the formation of both ether lipids [43–45] and very long chain fatty acids [46, 47].

**Figure 3.**
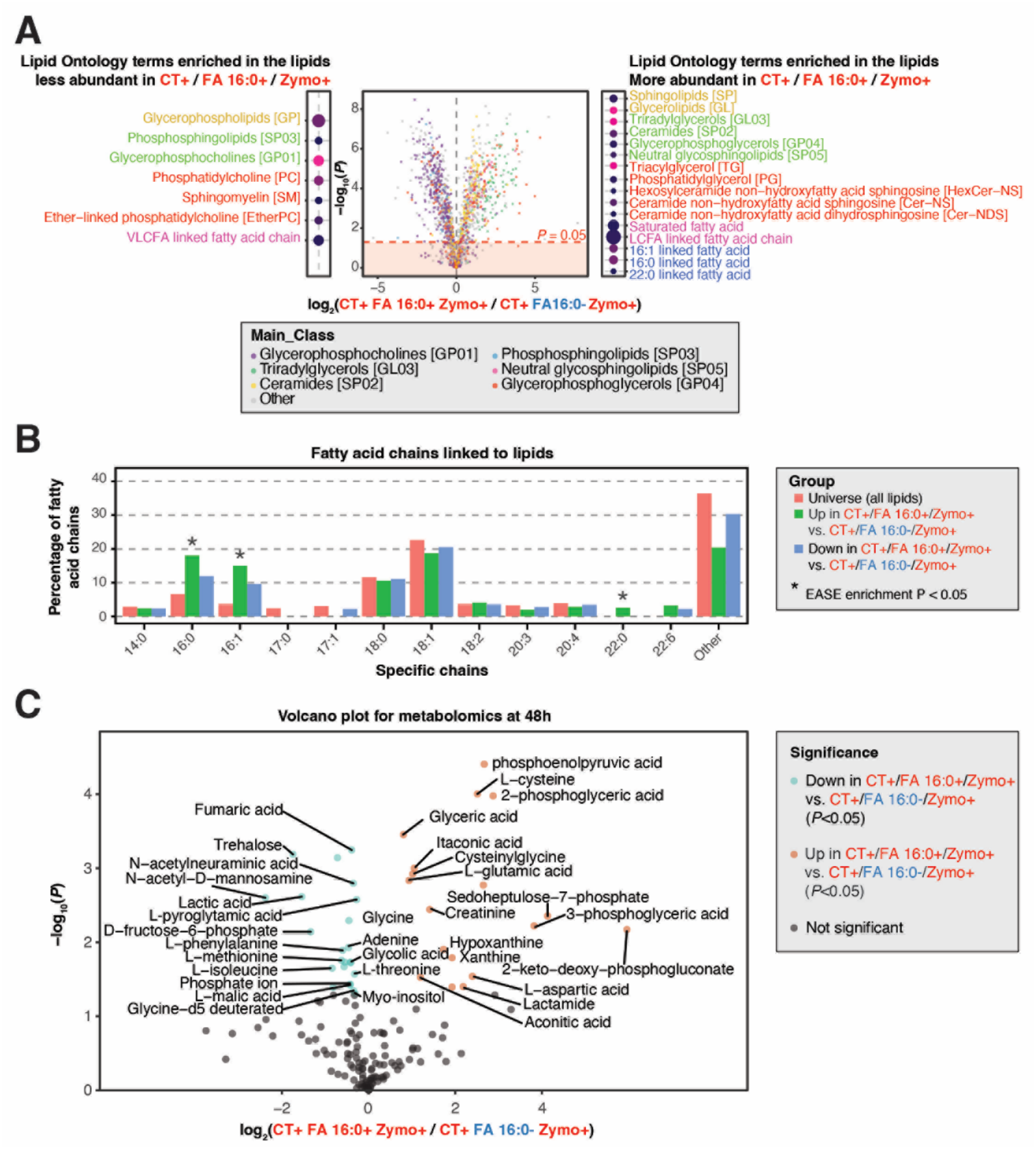
Palmitate alters lipid class and linked-fatty-acid, as well as metabolomic profile in activated RAW 264.7 macrophages. **(A)** Volcano plot representing the lipid changes between the groups cytokine + zymosan and cytokine + FA 16:0 + zymosan. The volcano plot (center) depicts individual lipid abundance changes colors represent specific main classes of lipids. Enrichment analyses were performed on the sets of lipids either decreased (right panel) or increased in abundance when RAW 264.7 macrophages were exposed to FA 16:0. Enrichment was performed using Lipid MiniOn with the full list of detected lipids as universe/background (EASE score *P*<0.05). (B) shows the distribution of the fatty acid chains linked to lipids star represent fatty acids enriched in abundance in the cytokine + FA 16:0 + zymosan condition. **(C)** Volcano plot representing the metabolite changes between the groups cytokine + zymosan and cytokine + FA 16:0 + zymosan.

Conversely, the lipids more abundant in the presence of palmitate (cytokine + FA 16:0 + zymosan) were enriched, as expected, in the fatty acid 16:0 linked to lipid head groups (EASE *P*<0.05, **Fig. 3A-B**). Interestingly, the same trend was observed for the fatty acids 16:1 and 22:0. These changes in linked fatty acid composition resulted in an increase in the proportion of linked long-chain fatty acids (LCFA, number of chain carbons between 14 and 22). In terms of lipid classes enriched in the presence of palmitate, we noted a strong increase in the sphingolipids of the class “Ceramides [SP02]” and of the glycerolipids of the class “Triradylglycerols [GL03]”.

### Metabolomics revealed changes in the central carbon metabolism, glutathione, and suggests the perturbation of the nitrogen metabolism

The presence or absence of palmitate modulated the metabolomics profile under pro-inflammatory and fungal-challenge condition (cytokine + zymosan) (**Fig. 3C**). First, core intermediates of the central carbon metabolism and mitochondrial respiration (e.g., D-fructose-6-phosphate, lactic acid, fumaric acid, L-malic acid, or free phosphate ion) were diminished in presence of palmitate, possibly reflecting a collapse of both glycolytic throughput and tricarboxylic acid (TCA) cycle, in line with the observed loss of intracellular ATP. Second, free adenine which serves as purine base for both adenylyl nucleotide and NAD^+^ was significantly depleted. Third, many amino acids and intermediates governing redox defense were also reduced in abundance, including glycine, L-pyroglutamic acid which is the intermediate of glutathione-salvaging cycle, as well as L-methionine, L-threonine, L-isoleucine and L-phenylalanine. In contrast, our analysis revealed multiple metabolites increased in abundance in presence of palmitate. First, we observed a build-up of lower glycolytic intermediates such as 2-phosphoglyceric acid, 3-phosphoglyceric acid, glyceric acid, and phosphoenolpyruvate contrasting with the depletion of upstream hexose phosphates and downstream lactate. These results suggest that the high fatty acid content could enter the central metabolism as acetyl-CoA (not detectable in GC-MS analyses) and overload in the central carbon metabolism with the accumulation of lower glycolysis intermediates (e.g., phosphoglyceric acid/glyceric acid). Second, palmitate drives an accumulation of aconitic acid and itaconic acid, suggesting a possibly lipid plus immune driven diversion of the TCA cycle. Third, we detected a marked elevation of hypoxanthine and xanthine, the final breakdown catabolites of purine nucleotides. Coupled with the depletion of adenine, this elevation indicates that rather than maintaining NAD^+^ salvage pathway, lipotoxic stress could accelerate purine degradation contributing to the exhaustion of high-energy nucleotide pools. Next, the glutathione breakdown fragment cysteinylglycine together with L-cysteine and L-glutamic acid accumulate in presence of palmitate. Because glycine is depleted and ATP is collapsed it is possible that the macrophages fail to condense cysteinylglycine and glutamate in glutathione. Finally, L-aspartic acid, the obligatory co-substrate required by arginosuccinate synthetase (ASS1) to condense citrulline and regenerate arginine, was significantly elevated, alongside an accumulation of creatinine, pointing to a possible functional bottleneck within the arginine-citrulline-NO and urea cycle axis.

### Palmitate disrupts nitrogen metabolism and the citrulline–NO (urea) cycle

The metabolomics data suggested a modulation of nitrogen metabolism. To investigate these changes, we integrated the proteomics and metabolomics data (**Fig. 4A**). The cytokine + zymosan treatment itself led to a strong decrease in L-proline and L-glutamate compared to the untreated control, possibly feeding the urea cycle via L-ornithine production. A similar pattern was observed in the urea cycle intermediate metabolites L-aspartate, fumarate and L-arginine. However, this increased nitrogen demand did not lead to urea production. We observed that part of the nitrogen was diverted to produce polyamines, with increased putrescine levels supported by strong induction of ornithine decarboxylase (Odc1) production. The addition of palmitate further increased Odc1 and putrescine production compared to cytokine + zymosan only. Palmitate also increased the levels of deoxyhypusine synthase (Dhps), possibly leading to an increase in hypusinated eukaryotic translation initiation factor 5A (elF5A). This pathway also feeds to the production of NO by the inducible nitric oxide synthase Nos2. Although smaller than cytokine + zymosan treatment, the addition of palmitate still led to a strong increase in Nos2 abundance. We measured the effect of palmitate on NO production in cytokine + zymosan-treated cells. Consistent with Nos2 induction by cytokine + zymosan, we observed significant increases in NO production (**Fig. 4B**). Palmitate reversed these effects, decreasing NO production to basal levels, beyond the small decrease observed in Nos2 levels. Because Nos2 produces NO by converting L-arginine to L-citrulline using NADPH as the electron donor, we measured the levels of this cofactor. While the palmitate treatment alone had no significant effect on the levels of NADP^+^ and NADPH (**Fig. 4C-D**), the cytokine treatment significantly reduced NADP^+^ and NADPH levels by 28% each. The combination of cytokine and palmitate further significantly reduced both NADP^+^ and NADPH levels. The addition of zymosan further reduced both NADP^+^ and NADPH levels.

**Figure 4.**
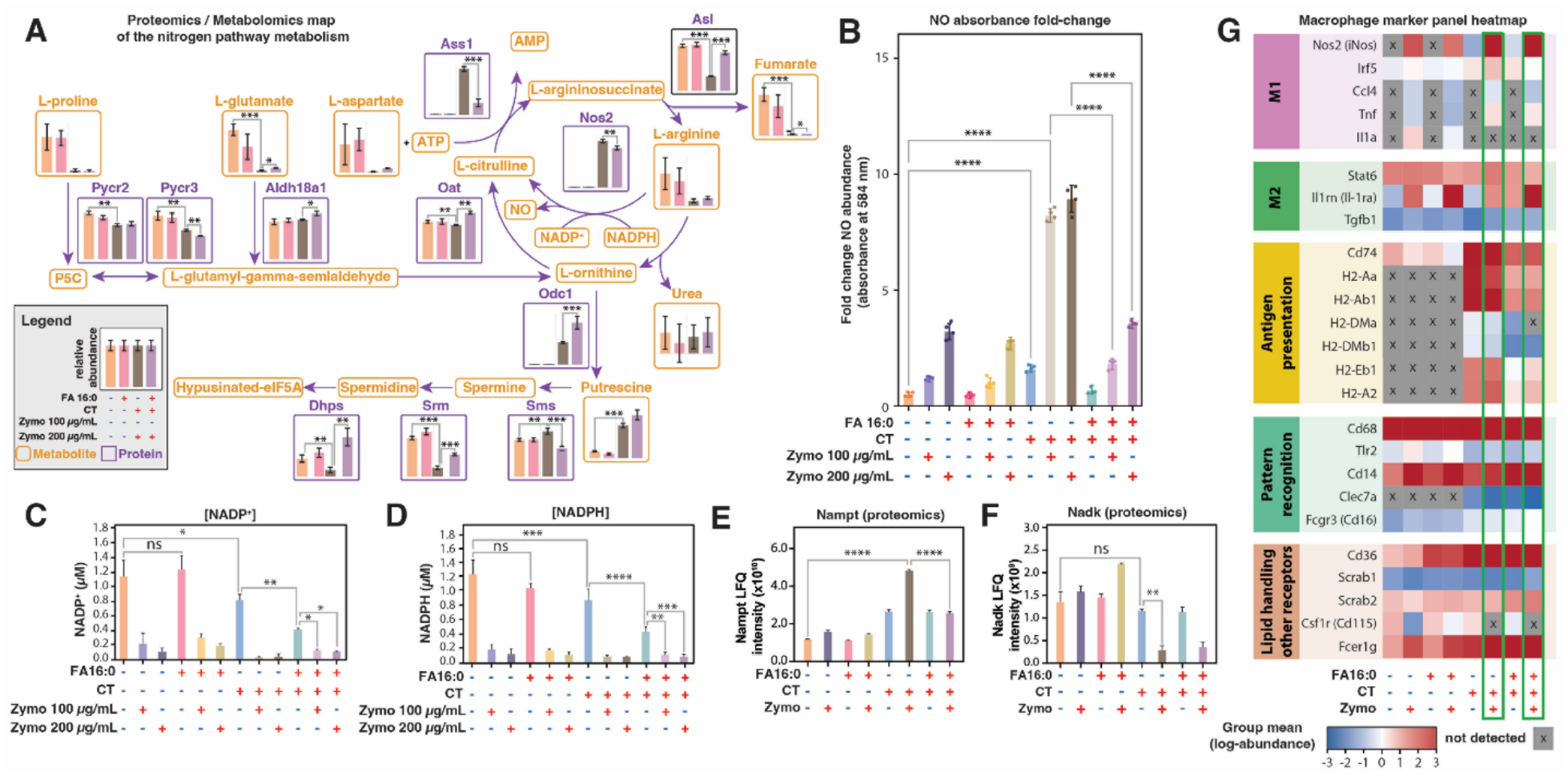
Palmitate uncouples nitrogen metabolism and blunts nitric oxide production via NADP(H) cofactor depletion without modulating macrophage polarization. **(A)** Integrated map of nitrogen, citrulline-NO and polyamine metabolism integrating proteomics (purple) and metabolomics (orange) in RAW 264.7 cells (n=4). Bar plots show relative abundance across control, cytokine, cytokine + zymosan, and cytokine + zymosan + palmitate groups. (B) Extracellular NO fold-change (Griess assay) in spent media following exposure to different regimen of cytokines, zymosan, and palmitate. **(C, D)** Intracellular concentration of NADP^+^ (C) and NADPH (D) across the indicated treatment conditions (n=4). (E, F) Proteomics LFQ intensity of the proteins Nampt (E) and Nadk (F) across the indicated treatment conditions (n=4). (G) Heatmap of mean log-abundances for curated macrophage functional markers at 48 h across all eight conditions (n=4; ×=not detected). Green boxes highlight the conditions cytokine + zymosan and cytokine + zymosan + palmitate. In the entire figure: ∗ *P*<0.05, ∗∗ *P*<0.01, ∗∗∗ *P*<0.001, ∗∗∗∗ *P*<0.0001; ns, not significant.

Because the NADP(H) cofactor pools likely caused NO depletion, we investigated the possible causes of this reduction. Nampt converts nicotinamide to NMN, and NAD kinase (Nadk) phosphorylates NAD into NADP. Nampt was found to be induced by cytokine + zymosan. The addition of palmitate impaired this induction (**Fig. 4E**). Nadk is reduced by cytokines and even further when combined with zymosan (**Fig. 4F**). The levels of Nampt and Nadk support reduced NADP(H) production. Together, these data show that palmitate disrupts the inflammatory regulation of nitrogen metabolism, blocking NO production through cofactor depletion.

To assess if the suppression of NO production is the result of an upstream transcriptional block, a general defect in macrophage activation, or an aberrant switch toward an anti-inflammatory M2 state, we examined a curated proteomic panel of macrophage lineage, polarization and immune activation markers across all eight conditions tested (Fig.4 G). Classical (M1) activation markers remained expressed. Notably, Nos2 (iNOS), the protein responsible for NO production, was strongly expressed in cells exposed to cytokines + zymosan, with or without palmitate, indicating that the depletion of NO production likely results from NADP(H) cofactor depletion. Similarly, other defining M1 markers had no stringent abundance modulation under palmitate co-exposure: the inflammatory chemokine Ccl4 [48], and the pro-inflammatory cytokine Tnf [49]. One notable exception is reduced Irf5 abundance in the presence of palmitate in addition to the cytokine + zymosan treatment. Irf5 is a known M1 metabolic transcriptional regulator [50] that serves as a metabolic brake on macrophage oxidative respiration during fatty acid lipotoxic stress, promoting glycolysis and suppressing oxidative phosphorylation [51]. General macrophage identity markers and pathogen sensing capability also seemed preserved, with stable levels of the pan-macrophage marker Cd68 and the essential Toll-like receptor Cd14. Alternative (M2) polarization markers that govern tissue repair and immune resolution did not show a coordinated induction. The primary immunosuppressive M2 state and pro-fibrotic Tgfb1 [52, 53] remained uniformly low in the presence and absence of palmitate, along with Stat6 [54, 55]. Cytokine priming induced the antigen presentation machinery, including Cd74, which chaperones MHC class II complexes, and the core MHC class II presentation heterodimers required for priming Cd4^+^ T cells [56, 57]. However, only a moderate modulation of the abundance of these proteins was detected in the presence of palmitate without a complete extinction of expression. Finally, no changes were observed in the lipid handling group. For example, there was no drastic change in the abundance of the fatty acid translocase Cd36 [58, 59], which facilitates the uptake of long-chain fatty acids such as palmitate after cytokine induction. Together, the data provide evidence that palmitate modulates energy metabolism by depleting NADP/NADPH and NAD/NADH pools, leading to selective uncoupling of NO metabolism, but does not silence pro-inflammatory immune activation, impair antigen-presentation competence, or drive alternative M2 polarization.

### Palmitate impairs macrophage antimicrobial effector function

Because NO production is an essential facet of macrophage antimicrobial defense, we evaluated whether the lipotoxic suppression observed in immortalized RAW264.7 macrophages translated into functional immune failure in primary murine bone marrow-derived macrophages (BMDMs). After differentiation, we assessed BMDM metabolic and antimicrobial capacity under palmitate co-exposure. Like RAW 264.7 cells, the combination of cytokines and palmitate significantly reduced total NAD(H) levels in BMDMs (**Fig. 5A**).

**Figure 5.**
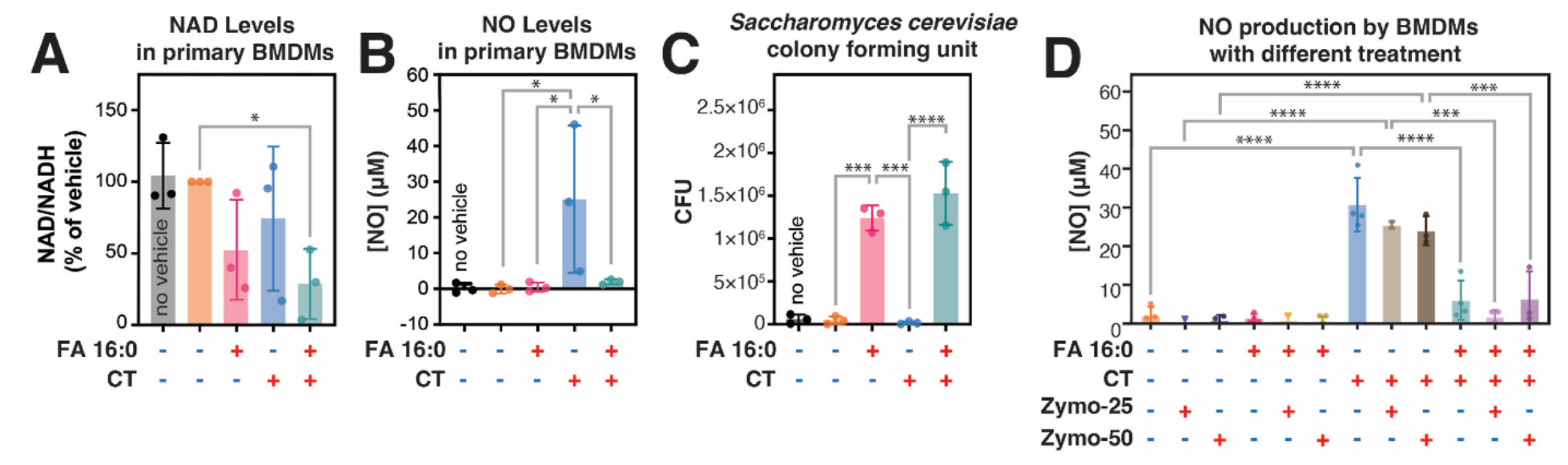
Effect of palmitate in primary bone marrow-derived macrophages (BMDMs). **(A) intracellular** NAD^+^/NADH levels (percentage of vehicle control) in primary murine BMDMs treated for 24 h with or without cytokines and palmitate. **(B)** Extracellular nitric oxide (NO) concentration (Griess assay) and **(C)** surviving *Saccharomyces cerevisiae* colony-forming unit (CFUs) following infection at a MOI of 1:1 in BMDMs primed for 24 h with palmitate and cytokines. **(D)** Extracellular NO concentration in BMDMs primed for 24 h +/- cytokines and palmitate, followed by a secondary 24-h challenge with 0, 25, or 50 µg/mL of zymosan. \**P*<0.05, \*\**P*<0.01, \*\*\**P*<0.001, \*\*\*\**P*<0.0001.

We next tested the effect of palmitate treatment on BMDM microbicidal function by measuring their capacity to clear live *Saccharomyces cerevisiae* (MOI=1), followed by quantification of extracellular NO accumulation (**Fig. 5B**) and surviving fungal colony-forming units (CFUs) (**Fig. 5C**). Cytokine-primed BMDMs effectively cleared the yeast infection (near-zero CFUs) while producing substantial NO (∼ 25 μM); however, palmitate co-exposure completely abolished NO release and led to a profound defect in yeast clearance (>1.5×10^6^ CFUs, **Fig. 5C**). We also evaluated NO production in BMDMs challenged with sterile zymosan at two dosing regimens (25 and 50 μg/mL) (**Fig. 5D)**. Consistent with RAW 264.7 cells, NO release was strongly induced by cytokines and was significantly suppressed by palmitate co-treatment across all conditions. Notably, unprimed BMDMs also cleared the yeast efficiently despite producing very low levels of NO (**Fig. 5B,D**), and palmitate blunted this baseline clearance as well (Fig.5 C), demonstrating that palmitate impairs both NO-dependent and non-NO-dependent antimicrobial mechanisms (such as phagosomal acidification or NOX2-mediated superoxide generation).

### Pharmacological dissection implicates specific pathways in palmitate-induced immune suppression

Palmitate roles are multifaceted: it can serve as an energy substrate, a metabolic precursor, or a signaling molecule; it can also be found on proteins as a post-translational modification and covalently bound to lipids (S-palmitoylation). To determine the palmitate-induced mechanisms behind macrophage immune suppression, we tested the effects of a panel of selective small molecules in RAW264.7 macrophages, combined with our cytokine + zymosan + palmitate treatments. As expected from our prior experiments, the cytokines + zymosan treatment strongly induced NO production (**Fig. 6A**), and this induction was strongly decreased after exposure to palmitate (with DMSO as vehicle control for the inhibitor panel).

**Figure 6.**
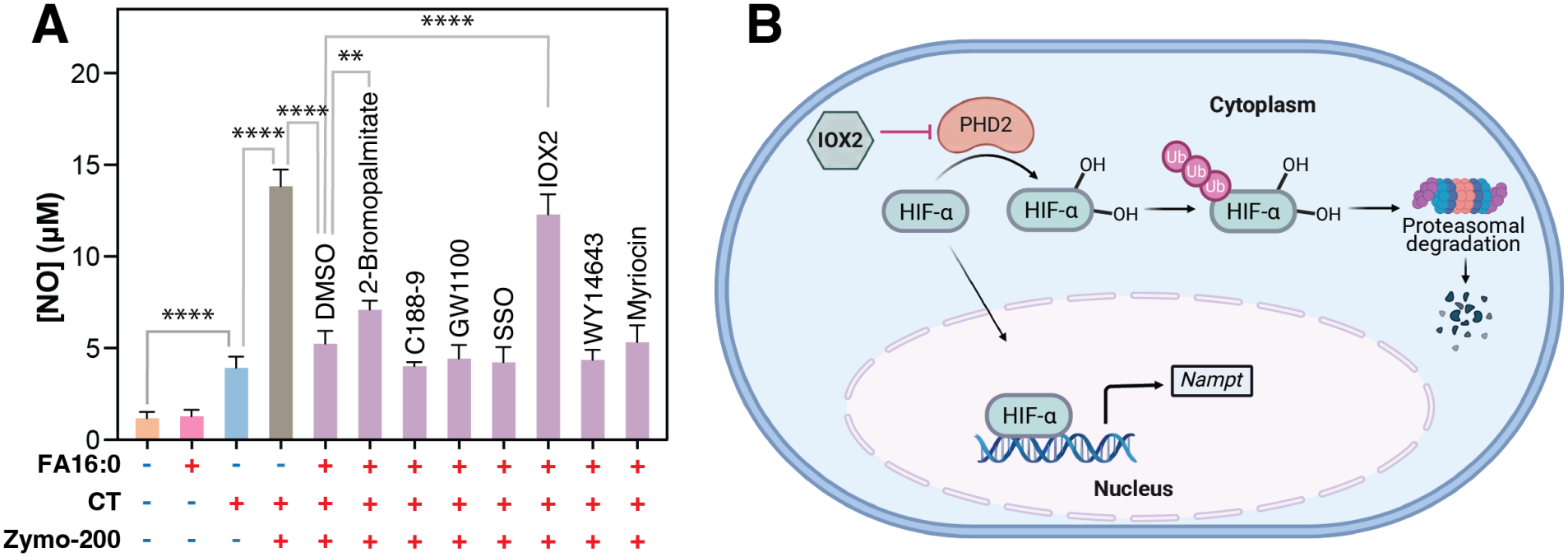
Pharmacological inhibition of prolyl hydroxylase 2 by IOX2 restores nitric oxide production in palmitate-challenged macrophages. **(A)** NO concentrations (Griess assay) in RAW 264.7 macrophages treated with different pharmacological agents after a pre-treatment with FA and cytokines for 24 h followed with a co-stimulation with zymosan alongside DMSO vehicle or the indicated small-molecule modulators. \**P*<0.05, \*\**P*<0.01, \*\*\**P*<0.001, \*\*\*\**P*<0.0001. **(B)** schematic illustrating IOX2-mediated inhibition of PHD2, preventing HIF-α hydroxylation, ubiquitination, and proteasomal degradation; the stabilization of HIF-α enables its nuclear translocation and transcriptional induction of targets such as *Nampt*.

Targeting cell-surface fatty acid receptor signaling (Gpr40 antagonist GW1100) [60, 61], scavenger-mediated lipid uptake (Cd36 inhibitor SSO) [62], Stat3 signaling (C188-9) [63], PPARα-driven β-oxidation (WY14643) [64], and *de novo* sphingolipid synthesis (serine palmitoyltransferase inhibitor myriocin) [65] failed to restore NO production. In contrast, blockade of protein S-palmitoylation using the non-selective palmitoyl acetyltransferase inhibitor 2-bromopalmitate (2-BP) yielded only a minor recovery of NO release (*P*<0.01). However, treatment with IOX2, a potent and selective inhibitor of hypoxia-inducible factor prolyl hydroxylase 2 (PHD2) [66], almost completely restored NO production back to palmitate-free levels (*P*<0.0001). By selectively blocking PHD2, IOX2 prevents HIF-α hydroxylation and subsequent proteasomal degradation, enabling its nuclear translocation to drive transcriptional programs governing central metabolism, urea recycling, and cofactor replenishment (**Fig. 6B**) [66–68].

## DISCUSSION

A functional innate immune response requires rapid and coordinated metabolic reprogramming to fuel the cells with the energy required for pathogen clearance. In this study, we evidence that saturated fatty acid overload (palmitate), synergistically with pro-inflammatory cytokine and pathogenic challenge (e.g., zymosan) triggers a collapse of the macrophage central metabolism, nucleotide metabolism, and ultimately of the NAD pool essential to meet the amount required for pathogen clearance. While palmitate and cytokines alone had a limited impact on the total NAD and ATP pools under basal conditions, their combination provoked a dramatic depletion of NAD(H), NADP(H), and ATP pools.

This metabolic failure directly parallels our finding in MIN6 pancreatic β cells, where palmitate and cytokines acted synergistically to accelerate β cell destruction in an early model of type 1 diabetes [19]. In both macrophages and β cells, sustained inflammatory stress and fatty acid excess suppressed Nampt, the rate-limiting enzyme of the NAD salvage pathway. Under immune activation, macrophages typically upregulate Nampt to replenish the NAD(H) pool consumed by high-turnover enzymes needed to mount an immune activation such as Parps and sirtuins [69–71].

Our multi-omics dataset provides an integrated map of how palmitate, pro-inflammatory signal, and zymosan remodel the proteome, lipidome, and metabolome of the macrophages. The lipidomics data evidenced that palmitate-treated cells accumulate lipid species that could be lipotoxic in large amounts including ceramides, triacylglycerol, and lipids containing the chain 16:0, 16:1, and 22:0. Conversely, we observed a depletion of essential membrane lipids such as phosphatidylcholine and mitochondrial cardiolipins, which are essential for the formation of a mitochondrial membrane potential and for the stability of the ATP production apparatus (e.g., oxidative phosphorylation complex) [72, 73].

The metabolomics data confirmed the abnormal functioning of mitochondria. Palmitate-exposed macrophages exhibited strong modulation of many glycolytic intermediates with the notable accumulation of lower glycolytic intermediates (e.g., 3-phosphoglyceric acid, 2-phosphoglyceric acid, phosphoenolpyruvate) suggesting a Randle-like metabolic bottleneck, here with fatty acid inundation could impose a feedback inhibition of the normal energy production in the macrophages [74, 75]. Concurrently, the cells exhibited an accumulation of cis-aconitate and itaconate, possibly indicating the diversion of the TCA flux away from isocitrate dehydrogenase. While aconitate generation via Acod1/Irg1 is a known immunometabolic mechanism to restrain excessive mitochondrial reactive species of oxygen (ROS) generation by inhibiting succinate dehydrogenase [76, 77]. Here, its unchecked induction in presence of palmitate could result in the uncoupling of the TCA cycle exacerbating further the drop of energy levels. NAD(H) serve as co-factor for multiple glycolytic and TCA cycle enzyme and the added saturated fatty acid pressure may contribute to depleting the NAD pool faster [26, 78]. To counter this bioenergetic and oxidative strain, macrophages had a higher abundance, likely as a compensation effort, of enzymes involved in glycolysis, pentose phosphate pathway, nucleotide biosynthesis and glutathione metabolism. However, metabolomics analyses suggested that this rescue attempt failed with the glutathione catabolite cysteinylglycine accumulated while free glycine, methionine, and L-pyroglutamic acid seemed exhausted [79]. Because glycine is depleted and ATP levels are collapsed, the cells cannot drive the ATP-dependent ligation steps catalyzed by glutathione synthase to assemble enough functional glutathione [80]. Similarly, the elevation of hypoxanthine and xanthine along with adenine depletion indicate that the purine salvage pathways are overwhelmed, shifting toward purine degradation, directly competing with the NAD salvage pathway for essential substrates [42, 69]. Thus, the metabolic burden of palmitate in macrophages results in an unrecoverable state of redox and energetic exhaustion.

A central finding of this study is that the disruption of NAD/NADP production altered the nitrogen metabolism and the citrulline/nitric oxide cycle. The combination of cytokines and zymosan led to a decrease in arginine. During inflammation macrophages upregulate inducible nitric oxide synthase (Nos2/iNOS) to convert L-arginine into citrulline and NO. We found that while Nos2 was properly induced, the disruption of NADP production by palmitate impaired the production of NO. With the citrulline-NO cycle stalled, the additional arginine is routed to produce more polyamines, evidenced by the elevated abundance of ornithine decarboxylase (Odc1), putrescine and deoxyhypusine synthase (Dhps). Polyamines play an important role in macrophage activation by serving as substrate for eIF5A hypusination, upregulating the translation of inflammatory proteins [81]. Under palmitate overload this pathway acts as a metabolic shunt converting nitrogen to polyamines while NO generation is paralyzed. Similar to our findings, genetic polymorphism of the *Nos2* gene leads to different levels of NO production and is associated with susceptibility of malaria infections and dissemination [82]. Together our data and the existing literature suggest that reducing the body’s ability to produce NO might have detrimental impacts on infections.

To evaluate the consequences of the metabolic disruption observed, we examined the effect of palmitate on bone marrow-derived macrophages (BMDMs). Our data evidenced that palmitate interfered in their ability to kill *S. cerevisiae* yeasts. In addition, palmitate blocked the production of NO, like what observed in immortalized RAW 264.7 cells. However, the yeast killing by the primary macrophages was found not to depend on NO production as they were also killed by cells not primed with cytokines, which is a requirement to produce NO. The ability of non-cytokine primed macrophages to kill yeasts without NO production suggests additional killing mechanisms. One potential killing mechanism is that the induction of superoxide by the yeast’s zymosan may be sufficient to kill *S. cerevisiae*. The mounting of this oxidative burst is generated by the phagosomal NADPH oxidase (NOX2) complex, which also requires cytosolic NADPH to generate superoxide ions. Another possibility is the acidification of phagosomes, which can also kill *S. cerevisiae* [83].

Metabolic syndrome, obesity, and diabetes mellitus are clinically characterized by fatty acid hyperlipidemia. Clinically these individuals suffer from increased susceptibility and severity in a variety of infections, including viral, bacterial and fungal infections. A prominent example is the COVID-19 pandemic, for which both obesity and diabetes emerged as risk factors associated with a poorer outcome of the disease [84, 85]. In fungal infections, diabetes was associated with 63% of the multidrug-resistant pathogen *Candida auris* in an international multicenter study [86]. Similarly, diabetes is a major risk factor for *Coccidioides* infections. A survey in Oklahoma found diabetes as the main comorbidity among coccidioidomycosis patients, being present in 27% of the cases [87]. In fact, treating diabetes along with antifungals is essential for a good treatment outcome [88, 89].

Pharmacological rescue point to actionable restoration of HIF signaling to rescue central metabolism, urea cycle, and NADP(H) co-factor pool. In our lipidomics analysis, palmitate co-expression drove a pronounced accumulation of ceramides along with a sphingomyelin depletion pointing at a concurrent activation of de novo ceramide synthesis and sphingomyelin degradation. While inhibition of de novo sphingolipid synthesis with the serine palmitoyltransferase inhibitor myriocin was insufficient to restore NO production, stabilization of HIF-1α via the PHD2 inhibitor IOX2 robustly rescued NO production. These findings are in line with the literature demonstrating a bidirectional regulatory link between HIF signaling and ceramide metabolism [90, 91]. While HIF activation has been shown to regulate cellular ceramide homeostasis and sphingolipid-modifying enzymes [90], stabilizing HIF1α with IOX2 in palmitate burdened macrophages likely reduces the ceramide induced mitochondrial dysfunction [92] by adjusting other metabolic pathways such as glycolysis, pentose phosphate, or cofactors (NAD(H)/NADP(H)) regeneration.

## Limitations of the study

Our study is not without limitations. First, while key bioenergetic and antimicrobial phenotypes were validated in primary BMDMs, our multi-omics discovery screen was conducted in immortalized murine RAW 264.7 line in culture media. Future work will need to focus on human primary macrophages to test our findings hold in the human genetic background. Second, because zymosan challenge models acute PAMP recognition, additional microbial challenges will be valuable to determine whether these metabolic mechanisms extend to bacterial or viral pathogens. Finally, our model tested acute 24-to-48 h palmitate exposure. Macrophages from patients with long-standing metabolic syndrome or diabetes may engage distinct adaptive programs to cope with sustained bioenergetic strain, warranting direct validation in macrophages isolated from human diabetic cohorts.

## Conclusion

Our study demonstrates that saturated fatty acid overload acts synergistically with pro-inflammatory cytokines to drive macrophages immunometabolism failure through the collapse of intracellular NAD(P) and ATP pools. This cofactor crisis results in the uncoupling of the nitric oxide synthase, stalling the citrulline-NO cycle. Our work also suggests additional pathogen clearance pathways stalling because of the co-factor pool loss, impairing both cytokine-mounted and primary fungal clearance. This work establishes a direct link to the elevated burden of opportunistic fungal infections in individuals with obesity or diabetes, highlighting some actionable metabolic targets such as IOX2.

## Acknowledgments

Part of the work was performed in the Environmental Molecular Sciences Laboratory, a U.S. Department of Energy (DOE) national scientific user facility at Pacific Northwest National Laboratory (PNNL) in Richland, WA. Battelle operates PNNL for the DOE under contract DE-AC05-76RLO01830. This work was supported by the National Institute of Diabetes and Digestive and Kidney Diseases grants R01 DK135832 (to S.A.T.), R01 DK138335 (to E.S.N.), U01 DK127786 (to R.G.M. and E.S.N.), and R01 DK060581 (to R.G.M.). E.S.N. was also supported by the Human Islet Research Network (HIRN) Catalyst Award (via U24 DK104162).

---

**Supplementary figure 1.**
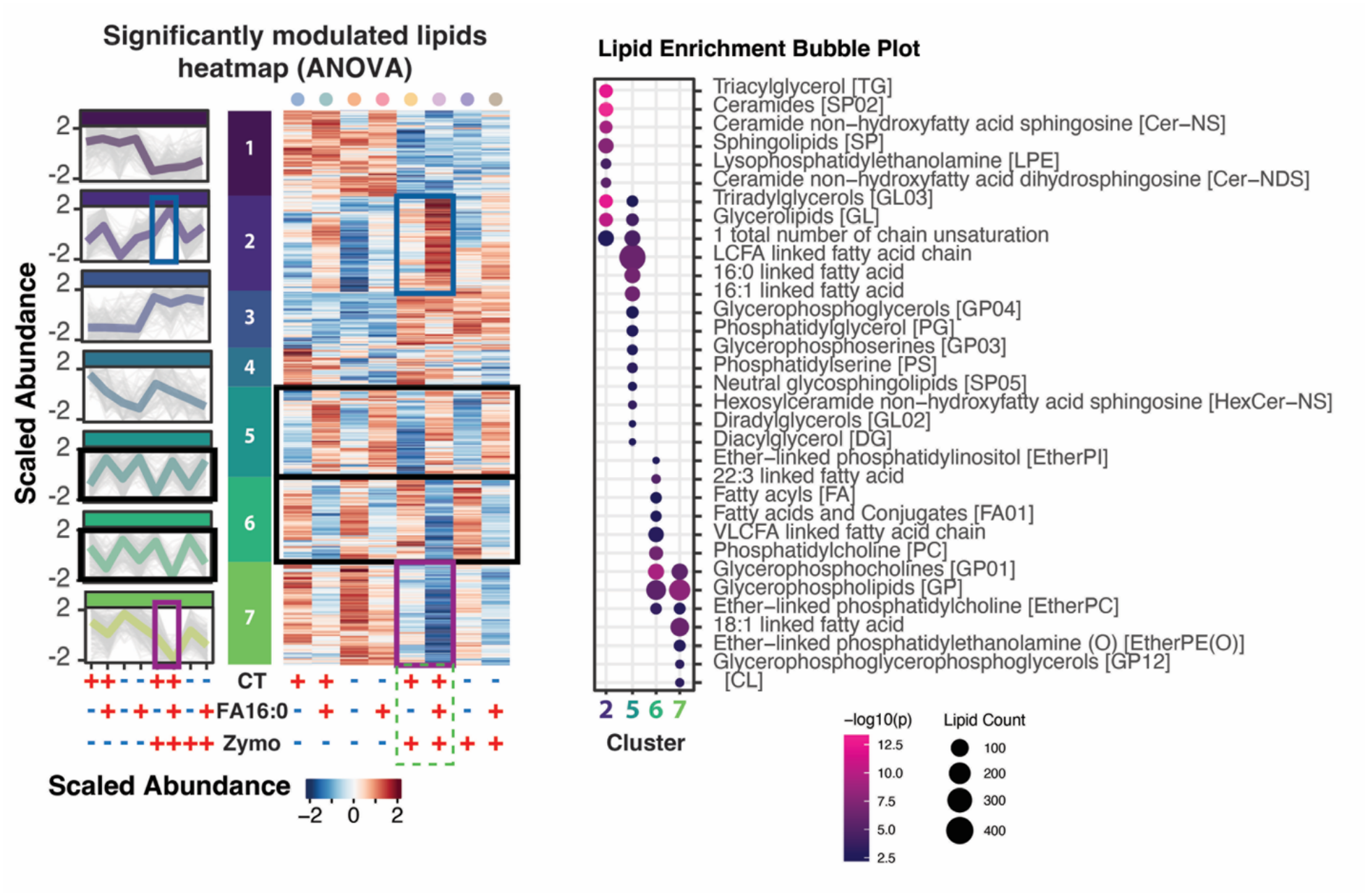
Fuzzy c-means clustering and ontology enrichment of significantly modulated lipid species across treatment conditions. **(Left)** bar plots and heatmap depicting abundance trajectories of the 7 fuzzy c-means (FCM) clusters black box highlight the FCM clusters 5 and 6, which exhibit a global palmitate driven regulation while the blue and purple boxes highlight the clusters 2 and 7 with lipids respectively increased or decreased in abundance upon stimulation with palmitate in addition to cytokine and zymosan treatment. **(Right)** Lipid ontology enrichment terms generated with LipidMiniOn. Dot sizes indicate the lipid count and color of the dot the −log10(*P*).

## Author contributions

Y.Y, S.S, M.L.S, E.C.E, E.G.S, and P.D performed the RAW cells and exposure experiments and subsequent biochemistry assays. D.Z-M performed experiments with BMDM. G.C, E.G.S, D.Z-M, Y.Y, E.S.N drafted the manuscript. M.C.B prepared the samples for multi-omics analyses and collected the metabolomics data. Y-M.K pre-processed the metabolomics analyses. V.L.P ran the lipidomic analyses. E.S.N performed the lipidomics pre-processing. K.A. ran the proteomics. Y.Y pre-processed the proteomics analyses. G.C Performed the statistical analyses for the omics analyses. G.C, Y.Y., J.D.N, R.G.M, S.A.T and E.S.N designed the experiments. J.D.N, R.G.M, S.A.T and E.S.N provided reagents and resources and acquired funding. All authors interpreted the data and revised and approved the manuscript.

